# Hyper-CITE: a probe-augmented GEM-X Flex single-cell assay for joint transcriptome, protein, sample hashing, and HLA donor identity profiling

**DOI:** 10.64898/2026.12.03.768729

**Authors:** Ryan T Davis, Gustavo A Reyes, Eric W Stawiski

## Abstract

Multimodal single-cell profiling can resolve engineered cell therapy heterogeneity, but reagent costs, sample throughput, and identification of cells within pooled preparations remain practical constraints. Here, we describe **Hyper**scaled **CITE**-Seq (Hyper-CITE), a workflow that combines cell hashing before antibody-derived tag (ADT) staining with GEM-X Flex v2 (APEX) probe-based gene expression (GEX) profiling and plate-based sample barcoding. We evaluated the workflow using four unedited or genome-edited cell preparations generated from three leukopak donors. In a matched comparison, hashed and independently processed cells generated highly correlated pseudobulk GEX and ADT profiles (Pearson r = 0.96 and 0.99, respectively). Hashtag oligo (HTO) readouts supported sample demultiplexing, while ADT measurements recapitulated surface protein changes associated with *TRAC* and *B2M* disruption. Custom probe spike-ins detected enrichment of CD19- and BCMA-targeting chimeric antigen receptor (CAR) transcripts in the corresponding engineered samples alongside endogenous gene expression. To provide an additional donor identity readout, we designed 157 probes targeting polymorphic motifs across seven human leukocyte antigen (HLA) class I/II genes. Clustering of HLA probe expression identified three donor-associated populations, with 96.7-97.7% concordance between cluster membership and expected donor origin inferred from HTO assignments. Donor-associated HLA profiles remained detectable in *B2M*-disrupted cells despite reduced cell surface HLA class I expression. Cost modeling projected 72-83% lower per-sample reagent and sequencing costs than the specified conventional workflow, depending on sequencing platform. Together, these results demonstrate that Hyper-CITE combines multimodal phenotyping, custom transgene quantification, and complementary sample and donor identity readouts in a workflow designed to support scalable characterization of allogeneic cell therapies.

## Introduction

Single-cell measurements of gene expression and cell surface proteins provide complementary information about the identity and state of individual cells. Methods such as cellular indexing of transcriptomes and epitopes by sequencing (CITE-Seq) and RNA expression and protein sequencing (REAP-Seq) established the use of oligonucleotide-conjugated antibodies to link protein measurements with the transcriptome of the same cell [1,2]. This combination is particularly useful when cell populations share broad transcriptional features but differ in surface phenotype, or when changes in RNA abundance do not directly reflect the abundance of a corresponding protein.

These capabilities are relevant to the development of engineered cell therapies, where variation in cell composition, activation, differentiation, and transgene expression may influence the properties of a final product. Single-cell studies of chimeric antigen receptor (CAR)-T cells have identified transcriptional features associated with clinical response, toxicity, and clonal behavior after infusion [3,4]. Allogeneic CAR-T cells introduce additional dimensions of heterogeneity through the combination of donor origin and genome engineering. For example, targeted CAR insertion and disruption of *PDCD1* can alter the functional properties of engineered T cells to reduce exhaustion, while disruption of *B2M* together with expression of a B2M–HLA-E fusion protein can reduce susceptibility to allogeneic immune rejection in preclinical models [5,6]. Characterizing these products therefore requires approaches that connect endogenous cell state with engineered features and donor identity.

Sample multiplexing provides one strategy for increasing the scale of these analyses. Cell hashing labels individual samples with distinct hashtag oligos (HTOs), allowing cells to be pooled before single-cell capture and subsequently assigned to their sample of origin [7]. The recently released probe-based Flex APEX chemistry from 10x Genomics provides an additional level of multiplexing through plate-based sample barcoding and supports combined gene and protein expression measurements [8]. The FlexPlex preprint further demonstrates that Flex-based workflows can incorporate transcriptomic, protein, perturbation, and hashing readouts [9]. Building on these approaches, introducing sample identity before staining with a large antibody panel could allow multiple samples to share a protein-staining reaction. However, the compatibility of commercial HTO reagents with the downstream barcoding steps and pooled antibody-derived tag (ADT) measurements within Flex APEX chemistry needs to be established for the specific workflow and sample types being studied.

Probe-based assays also introduce considerations for tracking engineered cells. Flex measures ligated synthetic probes rather than sequencing the cDNA of each captured transcript [10]. As a result, the standard gene expression (GEX) readout does not directly provide the transcript-derived single nucleotide polymorphisms used by genotype-based donor demultiplexing approaches such as demuxlet [11]. Engineered transgenes similarly require suitable probes when their sequences are not represented in the standard panel, motivating custom probe supplementation [12]. For allogeneic applications, donor-associated HLA sequence variation provides a potential additional identity readout. The IPD-IMGT/HLA Database supplies curated allele sequences that can guide the selection of motifs expected to differ across HLA backgrounds [13]. We hypothesized that a panel targeting these motifs could distinguish cells from different donors using probe-level expression patterns, without requiring direct sequencing of endogenous polymorphisms.

Here, we describe Hyper-CITE, which combines cell hashing before pooled ADT staining with Flex APEX GEX profiling and custom probe capture. Using unedited and genome-edited cells from three donors, we evaluate whether upstream hashing and pooling preserve molecular readouts, whether HTOs retain sufficient separation for sample assignment, and whether custom probes capture CD19-CAR and BCMA-CAR expression. We further test whether a custom HLA probe set provides a donor identity readout that complements experimentally applied sample labels. Together, these analyses evaluate a workflow intended to reduce the cost of multimodal single-cell profiling while retaining the information needed to characterize heterogeneous allogeneic cell therapy samples.

## Methods

### Generation of T cells

T-cell isolation, culture, and editing followed the procedures described previously with additional proprietary modifications to individual steps [5,6].

### HTO and ADT staining

D1 WT, D1 CD19, D2 DKO, and D3 BCMA cells were individually stained with TotalSeq-C anti-human Hashtag 1–4 antibodies (BioLegend, catalog nos. 394661, 394663, 394665, and 394667, respectively) in 25 µL staining volumes for 30 min at 4°C according to the manufacturer’s instructions. Following three washes, cells were combined into two pools comprising D1 WT (HTO1) and D1 CD19 (HTO2), or D2 DKO (HTO3) and D3 BCMA (HTO4). HTO-labeled pools and individual non-HTO samples were subsequently stained with TotalSeq-C Universal Human Cocktail v1 (BioLegend, 399905) at the manufacturer’s recommended concentration in 25 µL staining volumes for 30 min at 4°C. Following staining, cells were washed four times according to Wash Protocol 1 of the 10x Genomics Cell Surface Protein Labeling for Single Cell RNA Sequencing Protocols with Feature Barcode Technology demonstrated protocol (CG000149, Rev D). Briefly, cells were washed once with PBS containing 0.04% BSA, incubated in PBS for 5 min at room temperature, and washed three additional times with PBS containing 1% BSA.

All samples were fixed in Fixation Buffer B (4% formaldehyde in 1× Fix & Perm Buffer B; 10x Genomics, GEM-X Flex Sample Preparation v2 Kit, PN 1000781) for 24 h at 4°C according to the Fixation of Cells & Nuclei for GEM-X Flex Gene Expression protocol (CG000782, Rev D). Following fixation, samples were quenched with Quenching Buffer B and supplemented with Enhancer and glycerol (10% final concentration) before storage at −80°C until library preparation.

### Single-cell library construction

Single-cell gene expression (GEX) and antibody-derived tag (ADT) libraries were prepared using the 10x Genomics GEM-X Flex v2 Gene and Protein Expression workflow according to the manufacturer’s instructions (CG000835, Rev C). Following thawing, fixed cell concentrations were determined using a Nexcelom Cellaca automated cell counter, and 100,000 cells were allocated to each probe hybridization reaction. Probe-negative aliquots of the HTO-labeled pools were combined, whereas aliquots receiving custom CAR probes remained separate. Custom CAR and HLA probes were spiked directly into the corresponding CD19 or BCMA-CAR T hybridization reactions at 2.5 µL per reaction from working stocks containing 40 nM of each probe. Probe hybridization was performed for 24 h at 42°C, followed by individual sample barcoding using GEM-X Flex v2 Barcode Oligos for 2 h at 42°C.

Following barcode hybridization, samples were pooled at equivalent cell numbers based on pre-hybridization Cellaca counts, without additional counting at the pooling stage. Pooled samples were washed three times in Post-Hyb Wash Buffer B, with each wash consisting of a 10-min incubation at 37°C followed by centrifugation at 850 × g for 5 min at room temperature, according to the Pooled Wash workflow (Option 3.1A, CG000835, Rev C). Cells were subsequently resuspended in Post-Hyb Resuspension Buffer B and passed through a 30 µm pre-separation filter (Miltenyi Biotec). The final pooled cell concentration was determined using a Nexcelom Cellaca automated cell counter before loading onto a GEM-X FX Chip for GEM generation at a loading concentration of the number of barcoded samples multiplied by 10,000 cells/barcode.

Library preparation was performed according to the GEM-X Flex v2 for Multiplexed Samples with Feature Barcode Technology for Protein Expression user guide (10x Genomics, CG000835, Rev C). HTO and ADT features were captured within the same protein expression libraries. Library quality control was performed using a Bioanalyzer High Sensitivity DNA Assay Kit (Agilent) and Qubit dsDNA High Sensitivity Assay Kit (Thermo Fisher Scientific) following the manufacturer’s guidelines. Target library peaks at 260 bp were assessed using the Bioanalyzer before sequencing. Library concentrations were quantified using the Qubit dsDNA High Sensitivity Assay Kit (Thermo Fisher Scientific).

### Sequencing

Final gene expression (GEX) and antibody-derived tag (ADT) libraries were sequenced on an Illumina NextSeq 2000 using a P4 100-cycle kit, targeting a minimum sequencing depth of 10,000 reads per cell for GEX libraries and 5,000 reads per cell for ADT libraries. Cycle configuration was determined following the manufacturer’s recommended sequencing guidelines (Read 1: 54 cycles, Read 2: 50 cycles, Index 1: 10 cycles, Index 2: 10 cycles).

### Hyper-CITE data preprocessing

FASTQ files were processed using nf-core workflows coordinated by custom orchestration scripts. All workflows were run with Nextflow (v26.04.6). Gene expression (GEX) and antibody-derived tag (ADT) libraries were processed using nf-core/scrnaseq (v4.2.0-g3fc17b4) with Cell Ranger multi (v10.0.0), and read quality was assessed using FastQC (v0.12.1).

For CAR quantification, the standard GRCh38 reference genome was supplemented with the corresponding CD19-CAR or BCMA-CAR sequence and matching custom CAR probes were included in the Flex probe sets. ADT reads were quantified using the TotalSeq-C Human Universal Cocktail feature reference. HLA reads were quantified separately using GRCh38-2024-A and the custom 157-probe reference targeting seven HLA genes. Cell Ranger feature-barcode matrices were converted to AnnData for downstream processing.

### Quality control and sample assignment

Cell Ranger RNA count matrices were processed using nf-core/scdownstream (v0.0.1dev-g9b46a2b) in QC-only mode. Gene-symbol unification, isoform aggregation, and cell-cycle scoring were disabled. Quality control used the pipeline’s default filtering criteria with sample-specific overrides. Cells with mitochondrial counts exceeding 15% of total counts were excluded (max_mito_percentage = 15), in addition to cells failing the pipeline’s mitochondrial outlier filter. Median absolute deviation (MAD)-based filtering of log-transformed total counts was disabled (log1p_total_counts_nmads = 0). Doublet detection was configured to use Scrublet, doubletdetection (v4.3.0.post1), and scDblFinder (v1.24.0), with doublet_detection_threshold set to 2.

For HTO-labeled pools, HTO counts were obtained from raw feature-barcode matrices generated by a separate Cell Ranger multi run using a TotalSeq-C HTO feature reference. Demultiplexing was performed using nf-core/hadge (v1.0.0-gfa0c1e2) in hashing mode with HTODemux, MULTIseq, hashedDrops, GMM-Demux, BFF, and HashSolo. For each cell, the label supported by the greatest number of methods was selected as the consensus assignment; ties were classified as unresolved.

### Modality assembly and Seurat object generation

QC-filtered RNA count matrices were combined with ADT and HTO counts, HADGE consensus assignments, and HLA counts where available in MuData objects. Modality barcodes were matched to the finalized RNA cell set, and additional ADT or HTO barcodes were excluded. Pool-level objects were split using consensus sample assignments; cells classified as negative, doublet, unresolved, or unexpected were retained in separate unassigned objects. Globally unique cell identifiers were generated while retaining original barcodes in metadata.

H5MU objects were converted to Seurat using conversion module v1.0.2 with Seurat (v5.2.0) in R (v4.5.2), mapping RNA, ADT, HTO, and HLA modalities to separate assays while preserving their count layers. The resulting objects were saved as RDS files for downstream analysis.

### Downstream analysis and normalization

Downstream analyses were performed in R (v4.3.3) using Seurat (v5.5.1) [14], SeuratObject (v5.4.0), and sctransform (v0.4.3). Seurat objects from the two hashed pools and the independently processed D2 DKO sample were imported from RDS files and merged. Existing sample identifiers and HADGE consensus assignments were retained, and metadata specifying experimental condition, hashing status, and donor origin were added. Metadata manipulation was performed using tidyverse (v2.0.0).

Normalization was performed on the merged object before selecting cells for the gene expression (GEX) and HLA analyses. HLA probe counts were normalized using SCTransform [15,16] to generate the hla_SCT assay, with return.only.var.genes = FALSE to retain scaled residuals beyond the variable-feature subset. Hashtag oligo (HTO) and antibody-derived tag (ADT) counts were independently normalized using the centered log-ratio (CLR) transformation with NormalizeData (normalization.method = “CLR”, margin = 2), followed by ScaleData applied to all features in each assay. GEX counts were normalized using SCTransform to generate the rna_SCT assay. No additional regression covariates were specified.

### GEX integration, clustering, and cell type assignment

For GEX analysis, cells from the hashed pools were retained if their HADGE consensus assignment was HTO-1, HTO-2, HTO-3, or HTO-4. These cells were analyzed together with all cells present in the imported, independently processed D2 DKO object. Hashed cells with doublet, negative, or unresolved assignments were excluded from this analysis.

The rna_SCT assay was split by sample identity (sample_id), followed by variable-feature selection, scaling, and principal component analysis (PCA) using FindVariableFeatures, ScaleData, and RunPCA, respectively. PCA embeddings were integrated across sample-specific assay layers using IntegrateLayers with HarmonyIntegration [17]. The first 30 Harmony-integrated dimensions were used for uniform manifold approximation and projection (UMAP) visualization and shared nearest-neighbor (SNN) graph construction. FindNeighbors was run with the default neighborhood size of 20, and clusters were identified using FindClusters at a resolution of 0.5 with the default Louvain algorithm. Clusters were manually annotated based on canonical marker expression and assigned to five cell populations: B cells, CD4 T cells, CD8 T cells, NK/NKT cells, and proliferating cells.

### Pseudobulk correlation analysis

To compare D2 DKO cells processed with or without hashing, pseudobulk profiles were generated using AggregateExpression by summing the counts layer of the rna_SCT and adt assays across cells sharing the same sample_id. Pearson correlations were calculated across all features present in each assay between the independently processed D2 DKO sample and the hashed D2 DKO sample.

### Pseudobulk marker gene identification

For marker gene identification, counts were aggregated within each combination of sample identity and annotated cell population using AggregateExpression (assays = c(”rna_SCT”, “adt”), group.by = c(”sample_id”, “CB_CellType_l1”), return.seurat = TRUE). Cell population labels were assigned as the identities of the pseudobulk object. GEX markers were identified from the rna_SCT assay by comparing each population with all remaining populations using FindAllMarkers with test.use = “DESeq2” and only.pos = TRUE [18]. The default marker-return threshold of unadjusted P < 0.01 was retained. Returned positive markers were ranked within each population by Seurat’s average log₂ fold change (avg_log2FC), and markers for Figure 2b were selected using slice_max(order_by = avg_log2FC, n = 5).

### Design of the custom CAR probe sets

We designed custom probe sets to quantify CD19-CAR and BCMA-CAR transcripts alongside endogenous gene expression in Hyper-CITE. Candidate 50-nucleotide target motifs were selected from the CAR construct sequences wherein each motif comprised two adjacent 25-nucleotide probe-binding regions, each with 44–72% GC content, and a maximum homopolymer length of four was permitted across the target-binding sequence.

To minimize detection of endogenous human transcripts, we prioritized motifs spanning fusion junctions between distinct gene segments, within the single-chain variable fragment (scFv)-encoding regions, and within the bovine growth hormone (BGH) polyadenylation signal region. This strategy emphasized engineered sequence features rather than regions shared with endogenous transcripts. Multiple probe pairs were distributed across each construct to provide robust measurements of transgene expression.

The CD19-CAR and BCMA-CAR probe sets were included as custom spike-ins in the D1 WT + D1 CD19 and D2 DKO + D3 BCMA pools, respectively. Each pool therefore contained both a CAR-containing sample and a sample lacking the corresponding construct, allowing transgene-associated probe signals to be evaluated relative to background within the same probe-staining pool.

### Design of the custom HLA probe set

We designed a donor/recipient-agnostic HLA probe panel for GEM-X Flex v2 to distinguish cells using composite HLA probe profiles rather than individual allele-specific calls. Coding sequences were obtained from IPD-IMGT/HLA v3.64.0, retaining records without expression-status suffixes and with lengths of at least 1,000 bp for HLA-A, HLA-B, and HLA-C or 450 bp for Class II loci. Alleles were grouped by the first field of the HLA designation, and one representative sequence per group was used for initial motif discovery.

Overlapping 50-nucleotide windows were screened for valid DNA bases, the Flex v2 junction-base requirement, 44–72% GC content in each 25-nucleotide half, and a maximum homopolymer length of four. Class I motifs shared by all representative groups at a locus were excluded. Candidates were prioritized for within-group conservation, differentiation from non-target groups, and absence of exact cross-locus matches. For each Class I locus, all unordered diploid combinations of representative allele groups, including homozygotes, were encoded by motif presence in either allele. Motifs were selected greedily according to their reduction of collisions between binary genotype profiles. Selection stopped when genotypes were separated, no further splitting was possible, or a locus-specific limit was reached.

Selected Class I motifs and Class II candidates were evaluated against eligible reference records using the minimum exact-hit fraction among expected positive allele groups and the maximum fraction among expected negative groups. Tier 1 required ≥90% positive-group conservation and ≤5% negative-group occurrence; Tier 2 required ≥50% and ≤20%, respectively, for motifs not meeting Tier 1 criteria. Remaining motifs were assigned Tier 3. Lower-tier probes could be retained for complementary coverage or genotype discrimination.

Class II loci were evaluated as auxiliary identity markers using 139 example HLA pairings under a Class-I-matched stress test; loci with fewer than two matching alleles were considered potentially informative. HLA-DPB1, HLA-DQA1, and HLA-DRB1 were selected, with HLA-DQB1 included for redundancy. The resulting panel comprised 157 probe pairs: 19 for HLA-A, 28 for HLA-B, 14 for HLA-C, and 24 each for the four Class II loci.

Selected targets were reverse-complemented to generate two 25-nucleotide target-binding sequences and combined with workflow-specific GEM-X Flex v2 constant sequences, with 5′ phosphorylation specified for the right-hand oligonucleotide. Probe annotations were reconciled with reference transcript and standard whole-transcriptome probe-set metadata and exported in Cell Ranger custom probe-set format. The final 157-probe-pair panel was added to both Pool 1 (D1 WT and D1 CD19) and Pool 2 (D2 DKO and D3 BCMA) during Hyper-CITE library construction. Following sequencing, HLA probe expression profiles from the two pools were combined computationally and evaluated by dimensionality reduction and clustering. Donor-associated clusters were compared with sample identities established by HTO demultiplexing.

### HLA probe-based dimensionality reduction and clustering

HLA probe analysis was performed separately using only cells with HADGE consensus assignments of HTO-1, HTO-2, HTO-3, or HTO-4; the independently processed D2 DKO sample was not included as it did not contain the custom HLA probe set. HLA probe identifiers were extracted from the feature metadata of the hla assay, and the full probe list was supplied as the feature set for PCA on the hla_SCT assay rather than restricting the input to variable probes. The first 20 principal components were used to generate an HLA-based UMAP and to construct an SNN graph using FindNeighbors with k.param = 30. Clusters were identified from the hla_SCT_snn graph using Leiden optimization (FindClusters, algorithm = 4) at a resolution of 0.1 [19]. Unless otherwise specified, functions were run with default parameters.

### Data and Code Availability

All data supporting the findings of this study are available within the article and its supplementary information files or from the corresponding author on reasonable request. Raw sequencing data and processed files generated in this study have been deposited in the Gene Expression Omnibus (GEO) under accession number GSE355847. The custom Hyper-CITE processing code is available in the GitHub repository https://github.com/rdavis7559/HyperCITE_Data_Processing.git.

## Results

### Hyper-CITE produces high-quality single-cell data with increased throughput and reduced cost

We developed Hyper-CITE to increase sample throughput and reduce the cost of combined single-cell gene expression (GEX) and cell surface protein profiling. The workflow combines cell hashing prior to antibody-derived tag (ADT) staining with the plate-based probe barcoding of Flex APEX, allowing multiple samples to share a protein-staining reaction before further multiplexing for library construction **(Figure 1a).** Shared cell and Flex barcodes link the resulting GEX, ADT, and hashtag oligo (HTO) readouts, enabling molecular profiling and sample identification within the pooled workflow **(Figure 1a).**

**Figure 1.**
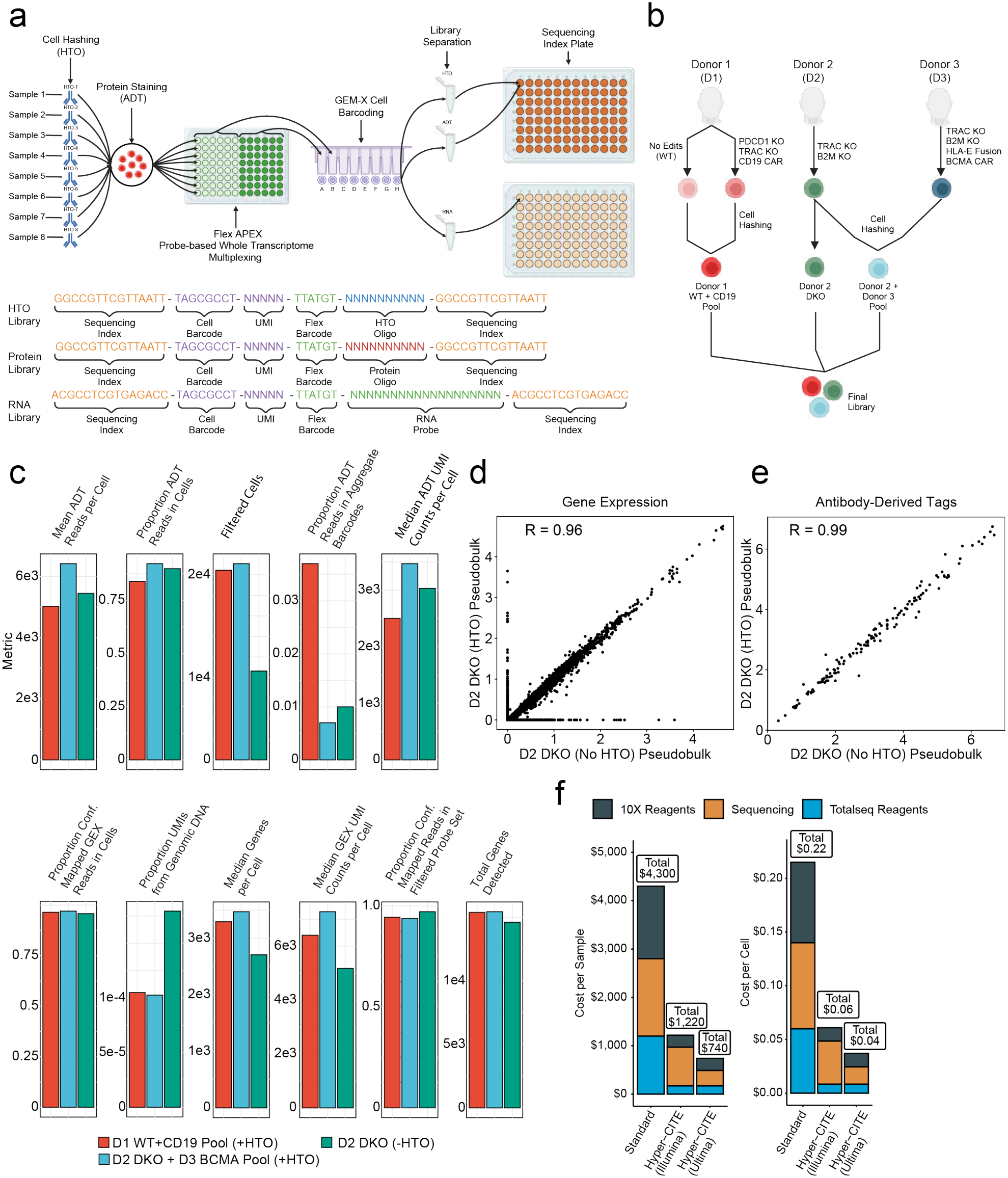
Hyper-CITE assay structure, experimental design, and QC metrics. **(a)** Schematic overview of the Hyper-CITE assay. Hyper-CITE combines cell hashing using HTOs to enable improved sample throughput for cell surface protein staining with ADTs. Flex APEX enables a further increase in sample multiplexing at reduced cost with probe-based whole transcriptome capture with sample identity maintained with plate-based probe barcoding. **(b)** Schematic overview of the experimental setup to validate the Hyper-CITE assay. Donor 1 (D1) leukopak material was split to generate both an unedited population of T cells (D1 WT) and a genome edited sample with a *TRAC* KO, *PDCD1* KO, and site-specific insertion of a CD19-CAR (D1 CD19). Donor 2 (D2) leukopak material was used to generate genome-edited cells with a *TRAC* KO and *B2M* KO (D2 DKO). Donor 3 (D3) leukopak material was used to generate genome-edited cells with a *TRAC* KO, *B2M* KO, site-specific insertion of both a BCMA-CAR and a B2M-HLA-E fusion protein (D3 BCMA). **(c)** Bar plots demonstrating the indicated QC metrics from the final libraries generated by Hyper-CITE. The QC metric is listed above each plot, and bars are colored by sample. **(d)** Scatter plot demonstrating the correlation between pseudo-bulked, SCT-normalized expression for all whole-transcriptome targeting probes between D2 DKO cells that were hashed and pooled with D3 BCMA cells or that were processed independently. Correlation coefficient represents results from Pearson correlation analysis. **(e)** Same plot as in d, but instead showing correlation of pseudo-bulked cell surface protein expression between D2 DKO cells that were hashed and pooled with D3 BCMA cells or that were processed independently. **(f)** Bar plots showing projected per-sample and per-cell costs for a conventional workflow using separate protein staining, 3′/5′ Universal chemistry, and Illumina sequencing, compared with Hyper-CITE using either Illumina or Ultima sequencing. Cost projections assume 20,000 filtered cells per sample and HTO multiplexing of at least 10 samples. HTO: hashtag oligo, ADT: antibody-derived tag, KO: knock-out, QC: quality control, SCT: SCTransform, WT: wild-type

**Figure 2.**
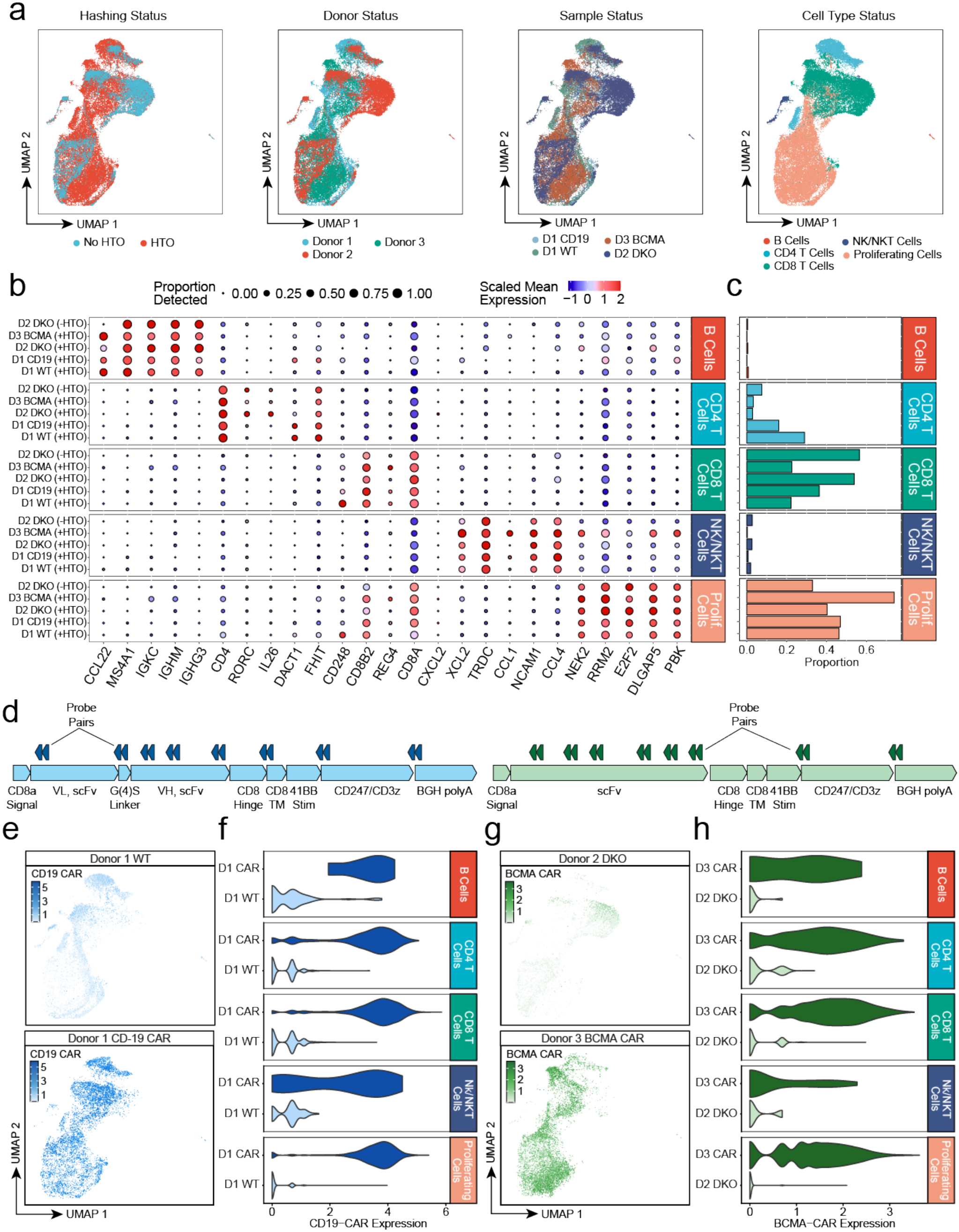
Hyper-CITE generates high-quality GEX data and enables quantification of custom transgenes. **(a)** UMAP plots generated from Harmony-integrated dimensionality reduction of GEX data. From left to right, cells are colored by: hashing status (samples +/- HTO pooling), donor leukopak status, original sample status, cell type identification. **(b)** Dot plot heatmap of the top 5 marker genes for the indicated cell types. Expression and detection values are separated by cell type and by sample. The size of each point represents the proportion of cells from the indicated cell type and sample for which the listed gene was detected (non-zero expression). The color of each point represents the scaled average expression for the listed gene in the indicated cell type and sample. **(c)** Bar plot demonstrating the proportion of the indicated cell type within each sample. Samples are arranged in the same order as in b. **(d)** Schematic diagram indicating the location of the individual probe pairs used for detection of the CD19-CAR (left) or BCMA-CAR (right) inserted into cells. **(e)** UMAP plots as in a, colored by the SCT-normalized expression of the CD19-CAR. Cells are separated into those derived from either the D1 WT sample (top) or D1 CD19 sample (bottom). **(f)** Violin plot of the SCT-normalized expression of the CD19 CAR within the indicated cell type and sample. **(g)** Same analysis as in e for the expression of the BCMA-CAR, separated into cells derived from D2 DKO (top) or D3 BCMA (bottom). **(h)** Same analysis as in f for the expression of the BCMA-CAR. UMAP: uniform manifold approximation and projection, GEX: gene expression, HTO: hashtag oligo, SCT: SCTransform, WT: wild-type

To validate this approach, we generated four samples from leukopak material originating from three donors **(Figure 1b).** Donor 1 material was split to generate unedited T cells (D1 WT) and cells containing *TRAC* and *PDCD1* KOs with site-specific insertion of a CD19-CAR into the *TRAC* locus (D1 CD19) [5]. Donor 2 material was used to generate cells containing *TRAC* and *B2M* KOs (D2 DKO), while Donor 3 material was used to generate cells containing *TRAC* and *B2M* KOs with site-specific insertion of a BCMA-CAR at *TRAC* and a B2M/HLA-E fusion protein at *B2M* (D3 BCMA) [6]. D1 WT and D1 CD19 were hashed and combined into one pool, while D2 DKO and D3 BCMA were hashed and combined into a second pool. An additional aliquot of D2 DKO was processed independently without HTO staining to provide a direct comparison with the hashed and pooled preparation **(Figure 1b).**

All final samples targeted a final filtered cell count of 10,000 cells, meaning that pooled samples should yield close to 20,000 cells and individual samples should yield close to 10,000 cells. Both hashed pools yielded approximately 20,000 filtered cells, with median detection of more than 3,000 genes and more than 6,000 GEX UMIs per cell **(Figure 1c).** Across the pooled and independently processed preparations, high proportions of GEX and ADT reads were assigned to cells, while only a small proportion of UMIs were attributed to genomic DNA (0.010-0.018%). Median ADT UMI counts were approximately 2,500–3,500 per cell across the three preparations, supporting the retention of both transcriptomic and cell surface protein measurements following sample pooling **(Figure 1c).**

To determine whether hashing and pooling altered the resulting molecular profiles, we compared pseudo-bulked expression from D2 DKO cells processed with or without HTO staining. Expression across whole transcriptome-targeting probes was highly correlated between the two preparations (Pearson r = 0.96), as was cell surface protein expression (Pearson r = 0.99) **(Figure 1d-e).** These results indicate that the addition of cell hashing and upstream pooling preserved concordant GEX and ADT profiles in the matched D2 DKO comparison.

Lastly, we modeled the combined cost of library preparation reagents, TotalSeq reagents, and sequencing for Hyper-CITE relative to a standard workflow using separate protein staining and 3’/5’ Universal chemistry with Illumina sequencing **(Figure 1f).** Projected costs decreased from $4,300 per sample for the standard workflow to $1,220 for Hyper-CITE with Illumina sequencing and $740 for Hyper-CITE with Ultima sequencing, corresponding to approximately 72% and 83% reductions in per-sample cost, respectively. The corresponding projected costs per cell were $0.22, $0.06, and $0.04 **(Figure 1f).** Taken together, these results demonstrate that Hyper-CITE generates high-quality multimodal single-cell data while enabling increased sample multiplexing and substantially lower projected costs.

### GEX readouts support inclusion of custom transgene quantification in Hyper-CITE

We next evaluated whether the GEX component of Hyper-CITE retained the ability to resolve cell populations across the pooled samples. We performed Harmony-integrated dimensionality reduction of the GEX data and visualized cells according to hashing status, donor, originating sample, and cell type annotation **(Figure 2a).** Cells from hashed samples and the independently processed D2 DKO sample occupied overlapping regions of the integrated embedding. The resulting data identified five annotated populations: B cells, CD4 T cells, CD8 T cells, NK/NKT cells, and proliferating cells **(Figure 2a).** These annotations were supported by population-associated marker expression, including *MS4A1* in B cells, *CD4* in CD4 T cells, *CD8A* in CD8 T cells, *XCL2* and *NCAM1* in NK/NKT cells, and *RRM2* and *E2F2* in proliferating cells **(Figure 2b).**

While the marker expression profiles supported common population assignments across samples, the relative abundance of these populations varied **(Figure 2b-c).** D1 WT contained a larger proportion of CD4 T cells than the edited samples, while CD8 T cells predominated in both the hashed and independently processed D2 DKO preparations. D3 BCMA contained the largest proportion of proliferating cells, with smaller B-cell and NK/NKT populations also detected across the dataset **(Figure 2c).** These results demonstrate that the pooled GEX readout retained the ability to characterize both shared cell populations and differences in sample composition.

We then tested whether custom probe spike-ins could extend this endogenous GEX readout to include quantification of the CAR transgenes. We designed multiple probe pairs distributed across the CD19-CAR and BCMA-CAR constructs, including their antigen-binding regions and downstream transgene sequences **(Figure 2d, Supplementary Table 1).** The corresponding probe sets were added to the D1 WT + D1 CD19 pool and the D2 DKO + D3 BCMA pool, respectively. This design placed a sample lacking the corresponding CAR construct alongside the CAR-containing sample within each probe-staining pool, allowing us to evaluate whether the resulting signal was enriched in the expected engineered population.

As expected, SCT-normalized CD19-CAR expression was elevated in D1 CD19 relative to D1 WT cells across the integrated GEX embedding **(Figure 2e).** This difference was maintained when expression was separated by cell type, including within the CD4 T-cell, CD8 T-cell, and proliferating populations **(Figure 2f).** Similarly, BCMA-CAR expression was elevated in D3 BCMA relative to D2 DKO cells, both across the embedding and within the annotated populations **(Figure 2g-h).** In both comparisons, low but non-zero CAR-probe signal was also observed in the samples lacking the corresponding CAR construct **(Figure 2e-h).** Together, these results demonstrate that custom CAR probe sets can be incorporated into Hyper-CITE to provide relative single-cell transgene quantification alongside endogenous gene expression and cell population characterization.

### HTO readouts support pooled-sample demultiplexing

Hyper-CITE enables high throughput and cost reduction by combining commercially available HTO labeling before ADT staining, allowing multiple samples to share an antibody-staining reaction, with subsequent Flex APEX processing, reducing per-sample library preparation and sequencing costs **(Figure 1f).** Oligo-conjugated antibody measurements can be affected by antibody concentration and technical background [20]. We therefore tested whether the separate Flex APEX barcoding step would support efficient HTO recovery and whether combining HTO reagents with a >130-marker ADT panel would alter sample demultiplexing or protein readouts. To test this, we added HTO tags to separate pools of samples: Pool 1 comprising D1 WT (HTO-1) and D1 CD19 (HTO-2) and Pool 2 comprising D2 DKO (HTO-3) and D3 BCMA (HTO-4). These pools were generated separately to allow for the addition of CAR-specific custom probe spike-ins **(Figure 2d).** Samples were pooled equally in the two pools, and Hyper-CITE libraries were constructed from shared TotalSeq-C handles on the HTO and ADT libraries.

The resulting data were aligned to either the TotalSeq-C Human Universal Cocktail v1 antibody sequences (for ADT data) or to the relevant the TotalSeq-C Hashtag reagent (for HTO data). The cells were demultiplexed using a standard pipeline (nf-core/hadge) and were assigned to one of 4 possible groups based on their consensus identity across 6 distinct HTO demultiplexing algorithms (see Methods): 1) *HTO-X* for cells confidently assigned to its corresponding HTO identity, 2) *doublet* for cell barcodes containing expression of multiple HTOs, 3) *negative* for cell barcodes with HTO expression that could not be classified by any algorithm, and 4) *unresolved* for cell barcodes with HTO expression that resulted in non-overlapping assignment of identity across demultiplexing algorithms. This resulted in the ability to correctly assign sample identity to individual cell barcodes based on their HTO expression **(Figure 3a-c)**. While we observed nearly equal pooling of the two samples from Pool 1 (48.9% vs 39.4%), we did observe that Pool 2 showed an unequal mixture of samples (19.6% vs 55.3%) **(Figure 3d)**. One likely explanation was that HTO-3 was used for the D2 DKO sample, which incorporated a *B2M* KO without a corresponding B2M-HLA-E fusion, resulting in loss of B2M, one of the two antigens targeted by the cell-hashing antibodies (B2M and CD298). For those cells that were captured, however, we observed high-quality HTO data which enabled accurate demultiplexing of that Pool **(Figure 3b-c).** Hyper-CITE data did not result in substantially higher doublet and/or incomplete classification rates (1.92-8.36% doublets, 1.95-16.1% negative) than is typically observed in standard cell hashing experiments **(Figure 3d)** [21].

**Figure 3.**
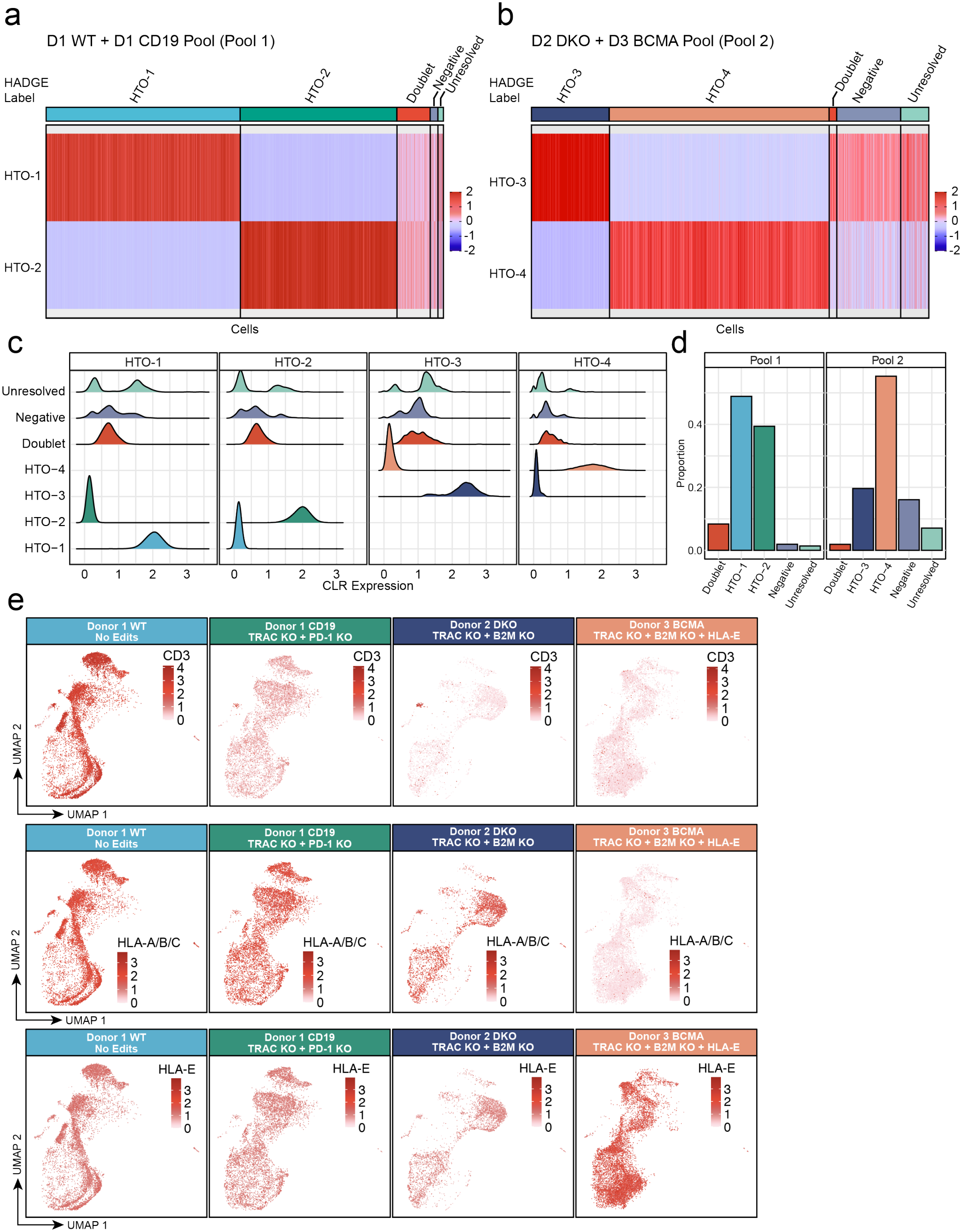
Hyper-CITE enables successful HTO demultiplexing and recapitulates expected surface protein expression of genome-edited cells. **(a)** Heatmap visualizing the scaled expression for either HTO-1 or HTO-2. Cells are ordered by their resulting classification output from the HADGE workflow. Data derived from hashed Pool 1, which represents a combination of D1 WT (stained with HTO-1) and D1 CD19 (stained with HTO-2) cells. **(b)** Heatmap visualizing the scaled expression for either HTO-3 or HTO-4. Cells are ordered by their resulting classification output from the HADGE workflow. Data derived from hashed Pool 2, which represents a combination of D2 DKO (stained with HTO-3) and D3 BCMA (stained with HTO-4) cells. **(c)** Ridge plots representing the CLR-normalized expression of the indicated HTO. Cells are colored and separated by their HADGE classification category. **(d)** Bar plots representing the proportion of cells with the indicated HADGE classification category within each hashed pool. Pool 1 represents cells pooled from D1 WT and D1 CD19 and Pool 2 represents cells pooled from D2 DKO and D3 BCMA. **(e)** UMAP plots, colored by the CLR-normalized expression of the indicated cell surface protein. Cells are separated by their originating sample with the associated genome edits listed in the header. HTO: hashtag oligo, HADGE: hashing deconvolution combined with genotype information, DKO: double knock-out, CLR: centered log-ratio, WT: wild-type.

The addition of cell hashing antibodies prior to staining with the TotalSeq-C Human Universal Cocktail v1 did not appear to impact the expected expression profile of surface proteins in our genome-edited cells **(Figure 3e).** All samples apart from D1 WT included a KO of *TRAC*, a core component of the TCR complex that is required for cell surface expression of CD3 on T cells [5]. As expected, Hyper-CITE demonstrated the absence of CD3 surface protein expression on all cells from these edit conditions **(Figure 3e)**. D2 DKO and D3 BCMA samples both contain a KO of *B2M*, a core component of MHC Class I complexes, which is required for cell surface expression of MHC Class I molecules (HLA-A/B/C) [6]. As expected, Hyper-CITE demonstrated the absence of HLA-A/B/C surface protein expression on all cells from D3 BCMA, which had undergone longer expansion post-editing than D2, and reduced expression in cells from D2 DKO relative to D1 WT and D1 CD19 **(Figure 3e)**. Lastly, D3 BCMA cells received a site-specific insertion of a B2M/HLA-E fusion protein into the *B2M* locus to restore resistance to NK-cell-driven cytotoxicity [6]. Correspondingly, Hyper-CITE data demonstrated increased expression for HLA-E within that sample relative to the other samples **(Figure 3e).** Taken together, these results demonstrate that the addition of cell hashing is feasible in the Flex APEX workflow and does not materially impact the quality of ADT data generated from samples pooled upstream.

### Custom HLA probes provide an identity axis for allogeneic donor mixtures

Allogeneic cell therapy products represent a unique matrix for characterizing CAR-T cell activity post-infusion with high specificity and sensitivity. Unlike autologous cell therapy products, where identification of engineered cells relies on capture of CAR transcripts with single-cell technologies, allogeneic products introduce an orthogonal identity axis. Global SNP profiles can be used to distinguish cells originating from distinct genotypes within the same sample, allowing for the identification of allogeneic donor cells from the blood samples of various patients generated using 3’ or 5’ targeting chemistries [11,22]. Hyper-CITE utilizes the fixed probe-based chemistry of the Flex APEX platform to dramatically improve sample throughput and reduce operational costs, but one core limitation of this approach is the inability to use the underlying SNP profile of the RNA molecules themselves to deconvolute samples from allogeneic cell therapies. We hypothesized that it may be possible to design a set of non-overlapping custom probes targeting the MHC Class I/II alleles to deconvolute cells arising from the distinct HLA haplotypes of donor/recipient pairings **(Figure 4a, Supplementary Table 2).**

**Figure 4.**
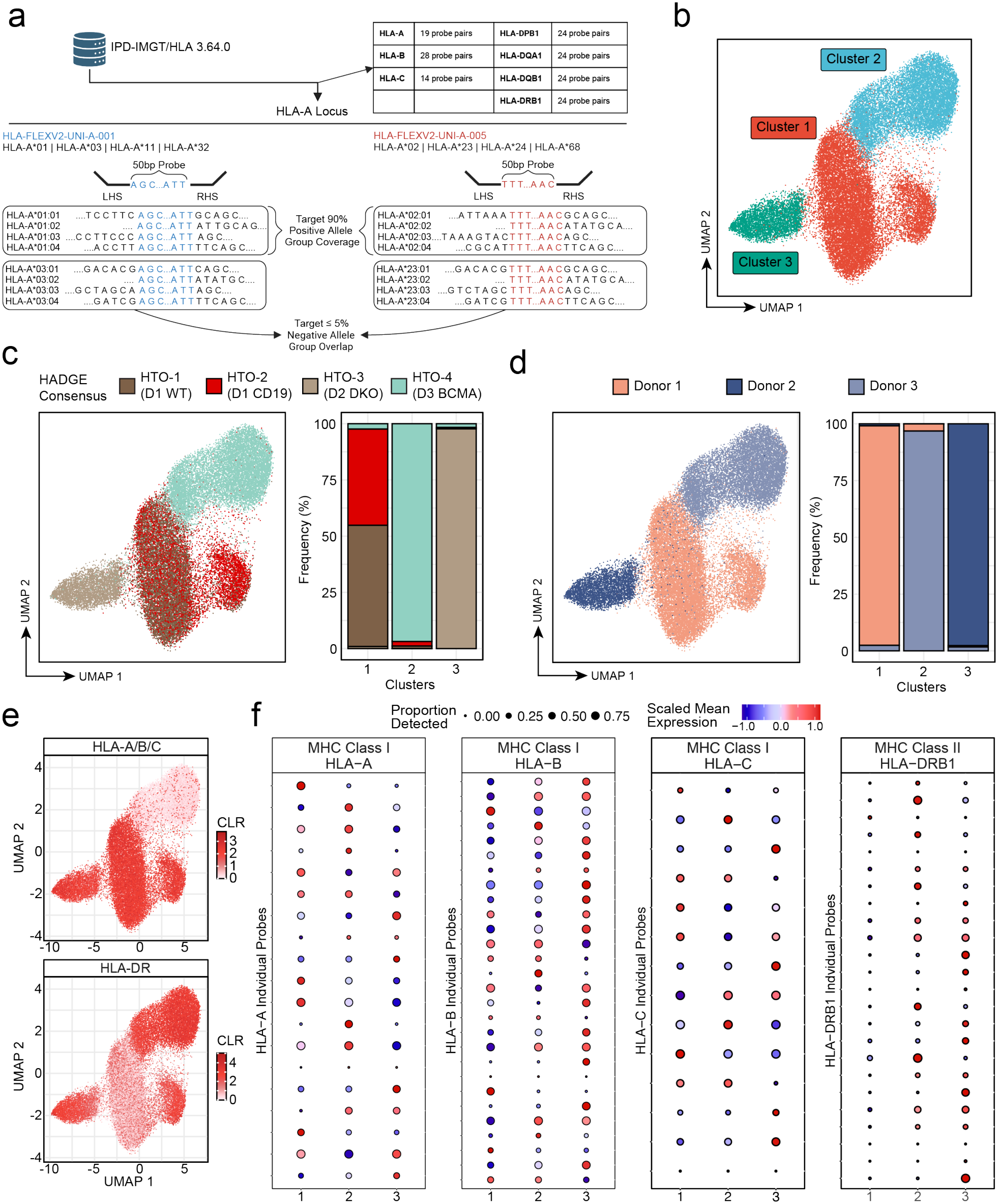
Custom HLA probe set enables deconvolution of distinct donors by haplotype. **(a)** Schematic visualization of the design philosophy for the 157 MHC Class I/II probe pairs used to deconvolute cells originating from donors with distinct HLA profiles. Individual probes were selected to maximize motif exclusivity within predicted positive HLA alleles, while minimizing overlapping allele motifs between probes. **(b)** UMAP plot generated from dimensionality reduction of the individual probe-level expression of the full 157 MHC Class I/II probe set. Cells are colored based on unbiased clustering of the cells using a shared nearest neighbor graph, followed by Leiden optimization. **(c)** Same UMAP reduction as in b, with cells colored by their HADGE demultiplexed (sample) consensus (left). The proportion of cells from the originating HADGE identity (sample) within each of the unbiased clusters identified is quantified in bar plots (right). **(d)** Same UMAP reduction as in b, with cells colored by their originating donor sample (left). The proportion of cells from the originating donor sample within each of the unbiased clusters identified is quantified in bar plots (right). **(e)** Same UMAP reduction as in b, with cells colored by their CLR-normalized surface protein expression for either a pan-Class I A/B/C antibody (top) or the Class II HLA-DR antibody (bottom). **(f)** Dot plot heatmap of the detected HLA probes for the indicated HLA locus. Expression and detection values are separated by HLA locus and by cluster. The size of each point represents the proportion of cells from the indicated cluster for which the listed probe was detected (non-zero expression). The color of each point represents the scaled average expression for the listed probe in the indicated cluster.

The design philosophy for the custom HLA probe set was to identify 50-bp motifs across all HLA alleles listed in IPD-IMGT/HLA which provided non-overlapping probe expression across distinct HLA haplotypes - one probe motif may be present in most alleles of HLA-A*01, HLA-A*03, and HLA-A*32, while another probe motif is only shared by most alleles of HLA-A*02, HLA-A*23, and HLA-A*24 **(Figure 4a).** The 50-bp design space was restricted to those matching the criteria of Flex APEX probes (44-72% GC content, maximum homopolymer length of 4 and a T in the 25^th^ bp location). Following iterative identification and refinement of potential probe candidates (see Methods), a final custom HLA probe set of 157 probes targeting a combination of MHC Class I/II alleles was identified: 19 probes for HLA-A, 28 probes for HLA-B, 14 probes for HLA-C, and 24 probes for each of HLA-DPB1, HLA-DQA1, HLA-DQB1, and HLA-DRB1 **(Figure 4a, Supplementary Table 2).** To validate the ability of these probes to deconvolute a mixed population of donors, this probe pool was spiked into both Pool 1 (Donor 1 WT+CD19) and Pool 2 (Donor 2 DKO and Donor 3 BCMA) during Hyper-CITE library construction. These samples were then sequenced and aligned to the custom HLA probe set using custom CellRanger parameters (see Methods). The data were combined bioinformatically, and dimensionality reduction and clustering were performed using the HLA probe expression profiles **(Figure 4b,f).** Surprisingly, unbiased clustering of the HLA probe set identified three distinct clusters of cells (Cluster 1-3), possibly corresponding to the original 3 distinct donor haplotypes present in the mixture **(Figure 4b,f).**

Given that Hyper-CITE is an inherently multi-modal assay, we were able to overlay the known identity of each cell from its resulting HTO antibody profile **(Figure 4c).** This result revealed that the clusters identified based on HLA probe expression shared substantial (96.7-97.7%) overlap with their expected sample of origin **(Figure 4c-d).** Importantly, cells derived from samples D1 WT and D1 CD19 shared the same starting donor material and should have clustered together with each other, which was observed **(Figure 4c).** This sample pool was mixed at a roughly 1:1 ratio, and Cluster 1 showed this expected distribution of cells (42.8% CD19 and 54.0% WT) **(Figure 4c).**

We observed that Donor 1, comprising cells from both WT unedited T cells and the edited CD19-CAR T cells, appeared to have generated two distinct subclusters **(Figure 4d).** We hypothesized that the CD19-CAR T cells, which had undergone further expansion following CD3/CD28 bead stimulation, may represent more activated T cells, and thus have shown upregulation for MHC class II expression relative to the WT cells. To determine this, we utilized the ADT assay to visualize the expression for HLA-DR on the surface of these cells, and confirmed that indeed HLA-DR was elevated only in the subset cluster of cells dominated by the D1 CD19 sample, indicating this fraction of Donor 1 cells likely captured both the MHC Class I and MHC Class II probe set, with limited capture of the MHC Class II probes in the WT sample **(Figure 4c,e).** We further observed that this probe set was compatible with our genome engineering approach for immune cloaking which removed MHC Class I expression from the cell surface via a *B2M* KO but did not impact the ability of the probe set to bind the RNA of the MHC Class I/II genes to enable donor demultiplexing **(Figure 4c,e)**. Together, these data demonstrates the feasibility of using a custom HLA probe set for donor deconvolution with Flex APEX chemistry.

## Discussion

In this study, we demonstrate that Hyper-CITE can combine endogenous GEX, cell surface protein expression, sample hashing, and custom transgene and HLA probe measurements within the same single-cell workflow. Across the tested preparations, these readouts retained information about cell populations, engineered features, and sample or donor origin **(Figures 1-4).** The approach builds on established multimodal and multiplexing methods rather than replacing them [1,7,9]. Its contribution is the integration of upstream commercial antibody-based hashing with pooled protein staining and Flex APEX processing, together with custom probe readouts tailored to the characterization of allogeneic cell therapies.

A practical advantage of Hyper-CITE is that samples are combined before staining with the larger ADT panel, allowing the cost of a protein-staining reaction to be distributed across multiple samples. This early pooling complements the downstream multiplexing provided by Flex APEX **(Figure 1a).** In the cost model presented here, based on real-world pricing our company experienced after discounts/incentives, estimated reagent and sequencing costs decreased from $4,300 per sample for a separately stained 3’/5’ Universal workflow with Illumina sequencing to $1,220 for Hyper-CITE with Illumina sequencing and $740 with Ultima sequencing, corresponding to approximately 72% and 83% reductions, respectively **(Figure 1f).** These estimates describe the combined effect of pooling, library chemistry, and sequencing assumptions; they should not be interpreted as the isolated contribution of hashing. Realized savings will depend on pool size, reagent utilization, sequencing depth, cell recovery, and the fraction of cells retained after quality control and demultiplexing. Likewise, the small pools tested here establish feasibility but do not directly benchmark performance at the maximum multiplexing capacity of the platform.

The matched D2 DKO comparison provides direct evidence that the addition of hashing and pooling preserved broadly concordant molecular profiles. Pseudobulk GEX and ADT measurements were highly correlated between hashed and independently processed cells, while endogenous GEX markers supported the identification of shared cell populations across preparations **(Figures 1d-e and 2a-c)**. Surface protein measurements also recapitulated the expected consequences of the introduced edits, including reduced CD3 following *TRAC* disruption, reduced HLA-A/B/C following *B2M* disruption, and elevated HLA-E in the sample carrying the B2M-HLA-E fusion **(Figure 3e).** These findings support compatibility with the tested engineering conditions. Nevertheless, a matched comparison in one sample and high aggregate correlations do not establish equivalence for every transcript, antibody, or rare population. Additional paired preparations would help quantify feature-specific effects and reproducibility across donors and sample states.

The HTO and HLA measurements address distinct identity questions. HTOs identify the sample to which a label was applied and can therefore distinguish preparations that originate from distinctly labeled samples, as demonstrated by D1 WT and D1 CD19 **(Figure 3a).** In contrast, HLA probe patterns are intended to identify distinct donor cells from mixed donor samples, for instance, by distinguishing allogeneic CAR-T cells from patient cells in post-infusion longitudinal blood samples. Consensus assignment across HTO demultiplexing algorithms, implemented using HADGE [23], provided sample labels for evaluating the HLA readout. However, agreement among algorithms is not itself an independent measure of assignment accuracy, and differences in negative or unresolved classifications between pools highlight the importance of sample-specific quality control. Hashing also identifies cross-sample multiplets rather than all possible multiplets; cells carrying the same hashtag cannot be distinguished by that label alone, which would require additional downstream processing to identify within-sample doublets via other algorithms such as scDblFinder [7,24].

Custom CAR probes extended the endogenous GEX readout to include engineered sequences. CD19-CAR and BCMA-CAR signals were enriched in the corresponding engineered samples, demonstrating that the probe-based chemistry can accommodate targeted transgene measurements alongside cell population characterization **(Figure 2d-h).** The D1 WT and D1 CD19 comparison is particularly informative because these preparations share donor origin. At the same time, low but non-zero signal in samples lacking the corresponding CAR means that detection of an individual probe count should not automatically be interpreted as evidence that a cell carries the transgene. Ambient RNA is a recognized source of ectopic signal in droplet-based scRNA-seq [25], but the origin of the background observed here remains to be established. Probe specificity, residual multiplets, and annotation uncertainty should also be evaluated. The present data support relative transgene expression measurements; establishing binary CAR-positive calls, a limit of detection, or absolute transcript abundance will require additional controls and orthogonal validation.

The custom HLA probe set provides a complementary route to donor identification within a probe-based assay. Conventional genetic demultiplexing uses sequence variation observed in endogenous RNA reads [11], whereas Hyper-CITE uses differential detection of probes designed against polymorphic HLA motifs. Across 157 probes targeting seven HLA class I/II genes, clustering identified three donor-associated populations with 96.7-97.7% concordance between cluster membership and expected donor origin inferred from the HTO labels **(Figure 4b-d).** Importantly, the unedited and CD19-CAR preparations from Donor 1 remained associated with the same donor-level cluster despite differences in engineering and culture history. These results demonstrate that a targeted probe panel can retain useful donor-associated information even when the standard transcriptomic readout does not directly sequence endogenous variants.

The compatibility of this readout with *B2M* disruption is particularly relevant to immune-cloaked allogeneic products. *B2M* disruption can reduce cell surface HLA class I complexes without removing the *HLA-A*, *HLA-B*, or *HLA-C* loci targeted by the probe panel. In our data, donor-associated HLA probe profiles remained detectable despite reduced surface HLA-A/B/C expression **(Figure 4c,e).** The RNA and protein measurements therefore provided complementary information: one retained donor-associated identity, while the other reported the altered surface phenotype. This distinction is consistent with the rationale for engineering *B2M*-disrupted, HLA-E-expressing allogeneic CAR-T cells [6]. However, detection of the expected surface phenotype in Hyper-CITE is not itself a functional test of immune evasion, which was not evaluated in the present study.

HLA probe expression also reflected cell state. Within Donor 1, the subpopulation enriched for D1 CD19 cells exhibited elevated surface HLA-DR, consistent with the proposed contribution of activation-associated class II expression to the observed subclustering **(Figure 4c-e).** Thus, a donor-associated HLA profile is not necessarily invariant across cellular states. Future assignment approaches should distinguish differences in motif detection from differences in total HLA expression and evaluate whether class I and class II probes contribute differently across cell populations, particularly within cell types that show high constitutive expression of class II such as dendritic cells or monocytes. The panel was designed using allele sequence information, but the present results demonstrate donor-associated clustering rather than sequence-resolved HLA typing. Shared alleles, cross-hybridization, and low expression could limit discrimination in donor combinations not represented here.

Several aspects of the study confine the scope of the conclusions. The HLA analysis included three donors distributed across two experimentally processed pools that were subsequently combined bioinformatically, rather than a single physical mixture containing all three donors. Moreover, donor identity, engineering condition, and culture history were not fully crossed across the experiment. Broader validation should therefore include independently HLA-typed donors, replicate mixtures across processing batches, shared or closely matched HLA backgrounds, and blinded donor assignment. Dilution series will be important for determining whether rare donor-derived cells can be distinguished from a large recipient background. Such studies are needed before extrapolating the observed cluster concordance to sensitivity or specificity for identifying allogeneic cells in post-infusion patient samples. Similarly, the sequencing-platform cost projections should be separated from claims of equivalent molecular performance across platforms, which were not established by the comparisons presented here, though others have demonstrated broad comparability of data generated on these platforms [26,27].

Taken together, Hyper-CITE provides a framework for combining cell state, engineered transgene expression, sample labels, and donor-associated HLA profiles at single-cell resolution. The ability to distinguish experimentally applied sample identity from endogenous donor identity is particularly useful for studies in which multiple preparations share a donor or in which cells from different donors coexist. With further validation of multiplexing scale, probe specificity, and donor assignment, this approach could support larger studies of manufacturing-associated heterogeneity, product comparability, and the behavior of allogeneic cells after infusion. The present work establishes the feasibility of these complementary readouts while identifying the additional benchmarks needed for their application to more complex biological mixtures.

